# Pre-trained language models broaden Anti-CRISPR discovery and uncover two novel families

**DOI:** 10.64898/2026.12.22.776244

**Authors:** Chuan Dong, Hangbo Zhu, Jiawei Chen, Yulei Yang, Chenhao Jiang, Jiyun Zhang, Leilei Zeng, Yong Zhang, Jiasheng Wu, Yuhui Sun, Feng-Biao Guo, Chengjun Zhang

**Affiliations:** State Key Laboratory for Development and Utilization of Forest Food Resources, Zhejiang A&F University, Hangzhou 311310, China; School of Pharmacy, Huazhong University of Science and Technology, Wuhan 430030, China; University of Chinese Academy of Sciences, Beijing 101408, China; Department of Respiratory and Critical Care Medicine, Zhongnan Hospital of Wuhan University, School of Pharmaceutical Sciences, Wuhan University, Wuhan 430072, China; College of Computer Science and Software Engineering, Shenzhen University, Shenzhen 518060, China; Integrative Science Center of Germplasm Creation in Western China (Chongqing) Science City, Chongqing Key Laboratory of Tree Germplasm Innovation and Utilization, School of Life Sciences, Southwest University, Chongqing 400715, China

**Author notes:** Corresponding authors: JW, YS, FG, CZ. These authors contributed equally: Chuan Dong, Hangbo Zhu, Jiawei Chen.

**Keywords:** Anti-CRISPR, CRISPR-Cas, Pre-trained language models, Genome-scale discovery, SpyCas9 inhibition

## Abstract

Anti-CRISPRs (Acrs) are difficult to identify from genomic data because they are rare, rapidly evolving, and often lack recognizable sequence conservation, making false positives a major bottleneck in experimental screening. Based on sequence-structure fusion, a rare-event discovery method was developed for Acr identification under genomic imbalance, together with structure-guided matching to prioritize likely inhibitory types. Applied to large-scale genomic data, 30 SpyCas9-targeting candidates were prioritized for experimental testing. Seven candidates exhibited inhibitory activity and represented two previously uncharacterized AcrIIA families and one recently described family. Among them, Acr-2 (AcrIIA41.2) showed stronger inhibition of SpyCas9 than the widely used AcrIIA4 under the same bacterial assay conditions. AlphaFold3-based modeling further suggested that AcrIIA41.2 may engage multiple interfaces within SpyCas9, providing a plausible structural basis for its strong activity. The method was independently evaluated on 84 *de novo*-designed proteins. The balanced CMF_SO model recovered 10 of the 14 active proteins while correctly rejecting 43 of the 70 inactive proteins, yielding a more favorable trade-off between retaining active candidates and eliminating inactive ones than existing predictors evaluated here. Together, these results expand the known repertoire of SpyCas9 inhibitors and establish a practical reference for discovering rare, rapidly evolving functional proteins.

**GRAPHICAL ABSTRACT:** 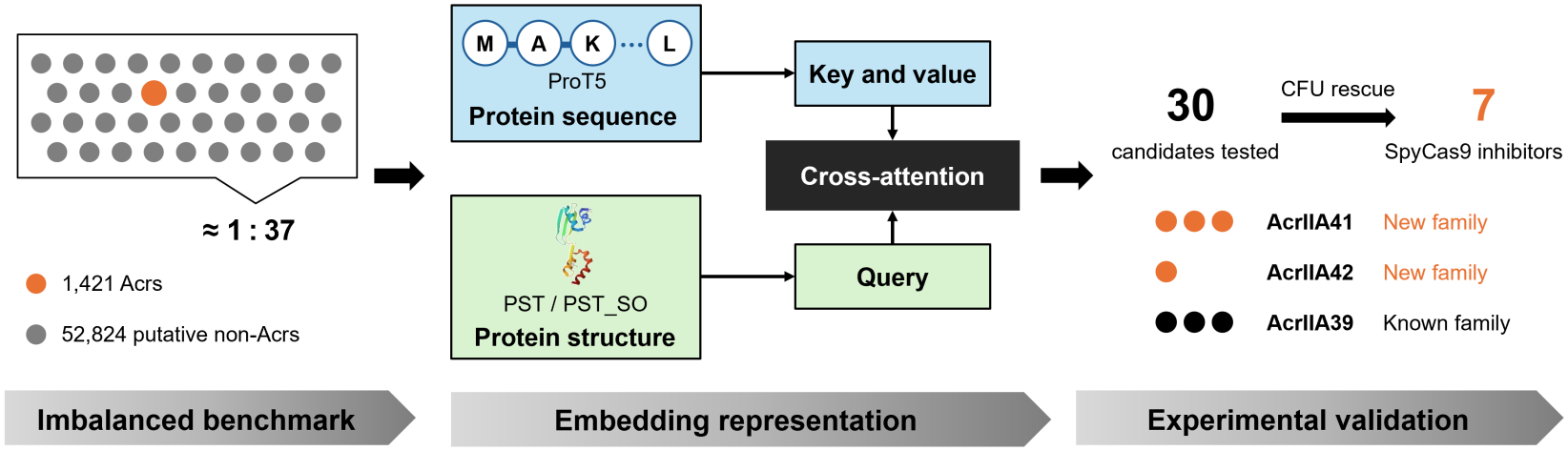

Our method employs pre-trained language models to identify rare Anti-CRISPRs from highly imbalanced genomic backgrounds. Large-scale screening and experimental validation identified seven SpyCas9 inhibitors belonging to two previously uncharacterized AcrIIA families and a recently reported AcrIIA39 family. Among them, AcrIIA41.2 showed strong SpyCas9 inhibition, expanding the anti-CRISPR repertoire and providing a framework for discovering rapidly evolving functional proteins.

## 1. INTRODUCTION

CRISPR-Cas systems provide adaptive immunity against invading nucleic acids in prokaryotes [1, 2], whereas phages and other mobile genetic elements (MGEs) have evolved diverse countermeasures to evade this defense. Among the most direct of these are anti-CRISPRs (Acrs), which suppress CRISPR-Cas activity [3, 4]. Acrs inhibit CRISPR-Cas systems through diverse strategies, including blocking crRNA loading or effector assembly [5–7], preventing target-DNA recognition [8], modifying or destabilizing Cas proteins, and redirecting complex assembly [9, 10]. Since their initial discovery, Acrs have become important not only for understanding the co-evolution between microbial defense and counter-defense, but also as programmable regulators of CRISPR-based technologies [11–13]. However, the currently known Acr repertoire represents only a small fraction of the diversity present in nature.

They are typically short, highly divergent in sequence [14], and often lack conserved motifs or recognizable domains, which makes homology-based discovery ineffective (such as BLAST/PSI-BLAST) for many novel families [15]. Furthermore, in real prokaryotic and viral genomes, bona fide Acrs are extremely rare relative to the vast background of unrelated genes, meaning that even modest false-positive rates can generate large numbers of spurious candidates. Existing computational methods have improved Acr prediction, but many are developed or benchmarked under relatively balanced settings that do not capture the severe class imbalance faced in practical genome mining [16–21].

Here, we developed a sequence-structure fusion framework designed to prioritize rare Acrs against a large non-Acr background. We evaluated the framework on an imbalanced benchmark, a hold-out set, and an independent collection of 84 experimentally tested *de novo*-designed proteins. We then used structure-guided matching to prioritize likely inhibitory types and experimentally tested 30 candidates. We identified seven SpyCas9 inhibitors, two previously uncharacterized AcrIIA families and one recently described family (AcrIIA39). In the bacterial resistance assay, one candidate Acr-2 (AcrIIA41.2) produced a greater CFU-rescue effect than AcrIIA4 [22].

## 2. MATERIALS AND METHODS

### 2.1. Dataset construction

We downloaded Acrs from Anti-CRISPRdb (http://gepa.org.cn/anti-CRISPRdb/), including entries labeled as ‘verified’ and ‘PLiterature’. Additionally, we also collected 33 newly validated Acrs published since the release of Anti-CRISPRdb v2.2, and the downloaded entries were merged with the newly collected verified Acrs resulting in a total of 1,421 Acrs as our positives (Figure 1, top panel). In microbial genomes, Acrs typically account for only a small fraction of all encoded proteins, whereas non-Acr proteins exhibit considerable sequence and functional diversity. Under such extreme class imbalance, even a model with a low false-positive rate may generate far more false positives than there are bona fide Acrs. Accurately excluding the vast number of highly heterogeneous non-Acr proteins is therefore one of the central challenges in large-scale genomic screening. The construction of negative datasets should take full account of the intended application of the model and reflect, as closely as possible, the diversity of non-Acr proteins in natural genomes. Although selecting negative samples from biological contexts similar to those of positive samples can help reduce potential confounding effects, excessive restrictions on the sources and feature distributions of negative samples may introduce sampling bias and compromise the objectivity of model performance evaluation [23]. Based on this consideration, we adopted a uniform sampling strategy across genomes to construct the negative dataset, preserving as much of the natural diversity of non-Acr proteins as possible. Specifically, we retrieved a total of 165,816 prokaryotic genome assemblies from the NCBI, and all of these genomes are at the complete genome or chromosome assembly level, and then performed PSI-BLAST searches [24] (five iterations with an e-value lower than 1 × 10^⁻4^) using the positives as queries against each of the 165,816 genomes, and retained only those genomes with no more than three significant hits. From these candidate genomes, we employed a uniform sampling strategy to construct the negatives (Figure 1, top panel). In detail, starting from the first gene, we selected one gene every 100 genes along the genome, keeping only those with a protein length shorter than 500 amino acids. The sampled sequences were further clustered using CD-HIT [25, 26] at a threshold of c = 0.7 to remove redundancy, and only entries with clear functional annotations were retained. This procedure yielded a final negative dataset containing 52,824 putative non-Acr sequences (the top panel in Figure 1). Apparently, our negatives were constructed using a uniform sampling strategy across genomes. This approach greatly increases the species and sequence diversity of the negatives, allowing the model to better learn features from negatives during training.

**Figure 1:**
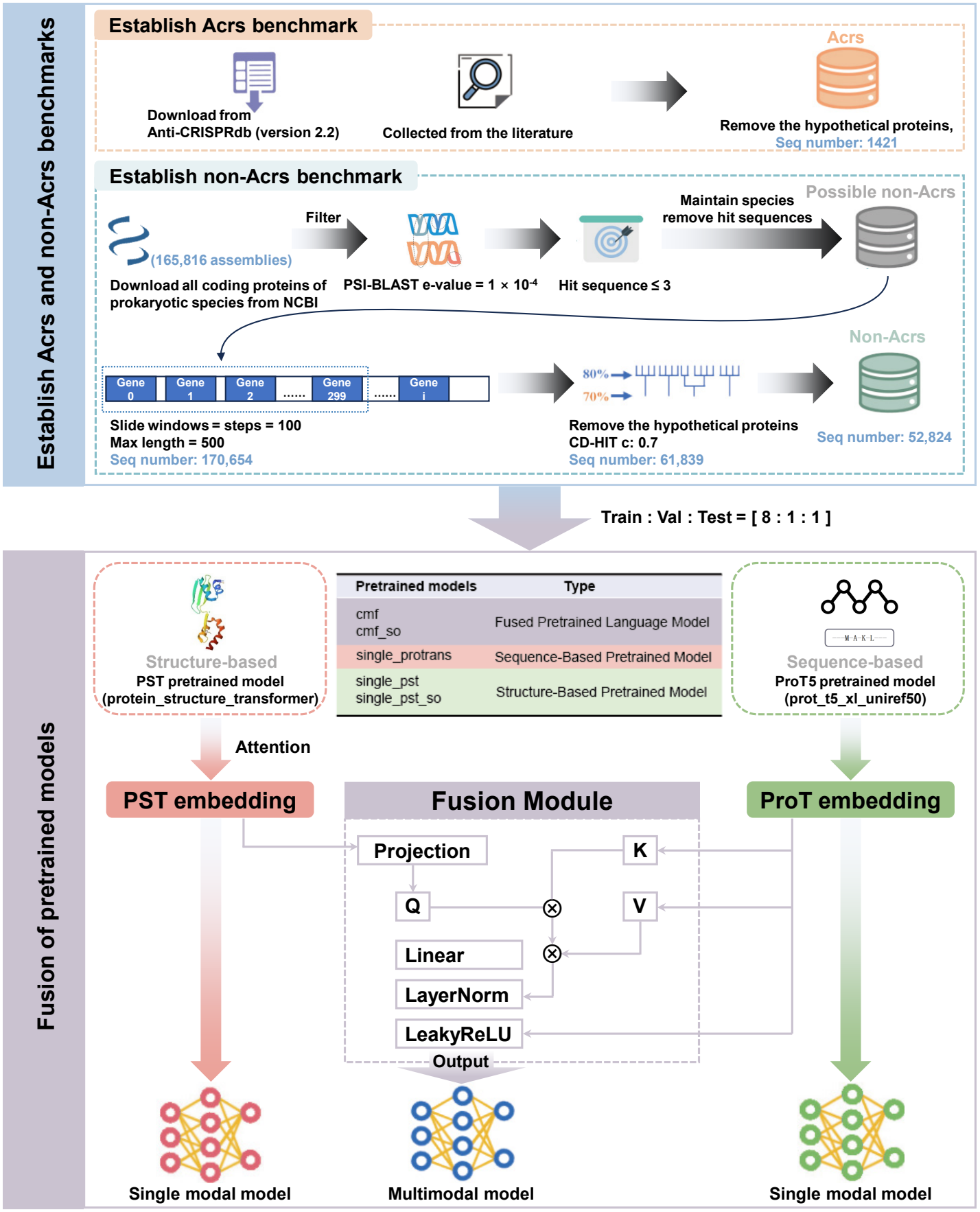
Workflow for the construction of benchmark and the design of the prediction framework. The top panel schematically illustrates the construction of the benchmark dataset. The positive set comprises entries from Anti-CRISPRdb v2.2 and Acrs discovered since its publication. Negative samples were constructed via window-based uniform sampling from genomes containing no more than three Acr hits. The bottom panel illustrates the detailed architecture of our model, highlighting the integration of sequence-based (ProT5) and structure-based (PST) pre-trained embeddings. These embeddings are fused via our designed cross-modal fusion module. Through this fusion, the generated high-dimensional embeddings simultaneously capture both sequence and structural features of Acrs and non-Acr.

The construction of biological datasets should take full account of the evolutionary characteristics and functional diversity of the proteins. This is particularly important when assessing redundancy among positive samples, as sequence redundancy does not imply functional redundancy. From a molecular evolutionary perspective, the effects of mutations on protein function vary considerably. Even a single amino acid substitution can substantially reduce or completely abolish protein activity [27, 28], which leads to that removing redundancy from the positive dataset solely on the basis of a sequence identity threshold may result in the loss of biologically meaningful sequence variation. Therefore, applying the same sequence identity threshold used for the negative samples to the limited number of positive samples for redundancy removal would lose sequence variation information related to functional differences. Base on the above, we merely reduced redundancy among the negative samples while preserving as much of the natural sequence diversity of known Acrs as possible. We emphasize that none of the 33 Acrs reported since the publication of Anti-CRISPRdb v2.2 were included in the negative dataset. This is because we first excluded sequences exhibiting similarity to those in the positive dataset and subsequently performed uniform sampling across genomes using the remaining sequences.

To facilitate further research and reproducibility, the datasets including positives (1,421) and putative non-Acr negatives (52,824) have been made freely available at Hugging Face via the link https://huggingface.co/datasets/Jumbol/ShieldBreaker_Benchmark_Dataset.

### 2.2. Internal benchmark evaluation and hold-out evaluations

The complete benchmark was divided into training, validation, and testing sets at an 8:1:1 ratio. Model parameters were fitted using the training set, model selection and decision-threshold setting were based on the validation set, and final performance was evaluated on the testing set. This procedure was repeated 10 times. For further comparison with other methods, the 33 post-Anti-CRISPRdb v2.2 Acrs and 150 randomly sampled negatives were removed before model training. The remaining data were repartitioned for model development, and model was retrained from scratch. The hold-out sequences were used only for evaluation. The procedure was repeated 5 times with independently sampled negative sets.

### 2.3. Embedding Features

We employed two types of pre-trained language models to capture complementary information of an inputted sequence. The first is the sequence-based pre-trained language model ProT5 (prot_t5_xl_uniref50), which extracts semantic features from sequence [29]. The second is the structure-aware pre-trained representation PST [30], which encodes structural priors related to three-dimensional conformations. Specifically, the ProT5-based embeddings are denoted as SingleProtrans, while the PST-based embeddings yielded two distinct embedding types SinglePST and SinglePST_SO. Among them, SinglePST and SinglePST_SO are based on pst_t33 and pst_t33_so, respectively. Furthermore, by leveraging a cross-attention mechanism, we derived two fused representations, termed CMF (combining ProT5 and PST) and CMF_SO (combining ProT5 and PST_SO) (Table 1; Figure 1, bottom panel).

**Table 1.** Feature embedding based on two types of the pre-trained models.

| **Pre-trained model** | **Feature embedding** | **Description** |
|---|---|---|
| ProT5 | SingleProtrans | Feature embeddings from ProT5 |
| PST | SinglePST | Feature embeddings from PST |
| PST_SO | SinglePST_SO | Feature embeddings from PST_SO |
| ProT5 and PST | CMF | Feature embeddings from ProT5 and PST |
| ProT5 and PST_SO | CMF_SO | Feature embeddings from ProT5 and PST_SO |

For multimodal fusion, let B denote the batch size and L denote the sequence length. The structural embedding, derived from PST or PST_SO, is represented as E_str_∈R^(B×L×d^_t_ ^)^, while the sequence embedding from ProT5 is denoted as E_seq_∈R^(B×L×d^_s_ ^)^. Among them the dt is the hidden dimension size of the last layer’s output in PST (1,280) and *d_s_* is the hidden dimension size of the last layer’s output in ProT5 (1,024), respectively. As the two embeddings differ in dimensionality, we perform a linear projection on the sequence embedding to align its feature dimension with that of the structural embedding, thereby enabling subsequent cross-modal integration.

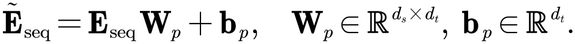

We further apply a structure-anchored asymmetric cross-attention mechanism, in which the structural embedding serves as the query (Q), while the sequence embedding serves as the key (K) and value (V). The attention scores were computed from Q, K, and V using the following equations.

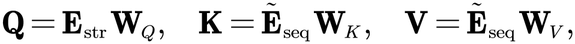

The intermediate attention output Z can be computed as the following, where d_k_ is the embedding dimension of the Q, K, and V vectors used in the attention calculation (512)

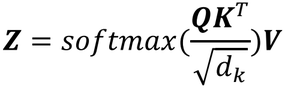

Unlike standard implementations, the aggregated features Z are processed through a non-linear output block consisting of a linear projection, layer normalization, and a LeakyReLU activation function with a negative slope of 0.2 (the following equation).

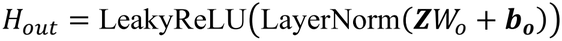

The output from the asymmetric cross-attention is combined with the original structural feature through a residual connection, yielding the fused representation (O) [31], which is then used for downstream model construction, as illustrated below.

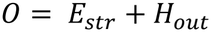

Model parameters are optimized based on the training and validation dataset, while performance is evaluated on the testing dataset. Optimization is performed using the Adam optimizer [32], with an initial learning rate of 1 × 10^⁻3^. To further enhance generalization, we employ the ReduceLROnPlateau scheduler to dynamically adjust the learning rate based on validation performance. Specifically, the learning rate is decayed by a factor of 0.5 if the validation loss stagnates for 5 consecutive epochs. The entire training process spans 100 epochs. Using a fixed 8:1:1 ratio, we generated multiple data splits with distinct random seeds. For each split, we independently repeated the training, validation, and testing procedure.

### 2.4. The loss function in the training and optimization process

We adopted two types of loss functions to train our models. The first loss function we employed is based on soft precision loss, encouraging the model to be more accurate when predicting positive samples. Models trained with this loss function are referred to as the conservative version. The soft precision loss can be calculated according to the following equation, where ɛ is a constant, which is set to a constant value 10^-7^ in this work.

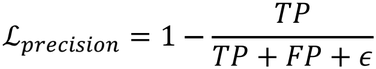

The second loss function we employed is based on focal loss that focuses more on hard-to-classify samples [33]. In our training process, we set the focusing parameter γ = 0.7 to enhance the model’s attention to positives. Additionally, to better address class imbalance and improve positive class prediction, we also set class-specific weights, assigning different loss weights to negative and positive classes. Letting the weights for negative and positive classes be ω_0_ and ω_1_ respectively, the resulting loss function is defined as follows:

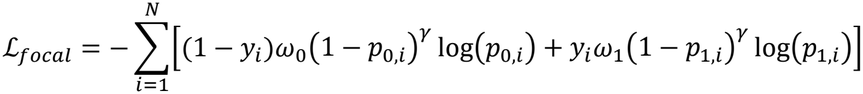

Where N denotes the batch size; *y_i_* ∈ 0 and 1 represents the sample label; *p*_0,*i*_ and *p*_1,*i*_ represent the predicted probabilities of the *i*^th^ sample belonging to the negative and positive classes, respectively. Empirically, we set the weight for negative samples (ω_0_) to 2 and for positive samples (ω_1_) to 3.2. This configuration assigns greater emphasis to positive samples, enhancing the model’s ability to recognize positive instances while mitigating the adverse effects of data imbalance. Models trained using this focal loss are referred to as the balanced version. Model trained by ℒ*_precision_* can as a baseline to evaluate whether the introduction of focal loss improves the balance between precision and recall.

### 2.5. Inference of Acr inhibitory types

Self-targeting refers to the CRISPR-Cas system targeting other regions of its own genome, which can lead to the occurrence of autoimmunity. To mitigate this risk, these species are expected to have anti-CRISPRs to suppress autoimmunity [34–36]. We collected all entries exhibiting self-targeting generated by Watters et al. [37] and retrieved the corresponding sequencing data from NCBI. Then the prophage regions were identified using PHASTEST [38]. Genes located within these prophage regions were treated as putative Acr candidates [39, 40], and the CRISPR-Cas type present in the same genome was recorded as the inferred inhibitory type target. To reduce redundancy in the prophage-derived protein set and lower downstream computational cost, sequence redundancy was reduced using CD-HIT at a 90% identity cutoff. ESMFold is computationally efficient, therefore we used ESMFold [41] to predict the three dimensional structures of proteins derived from prophage regions. This structure database is called TypeDB. To detect the inhibitory type, structural alignment between candidate Acrs and TypeDB was performed using Foldseek, and the inhibitory type of this best-aligned target in TypeDB was assigned to the candidate Acr as its predicted type. The TypeDB is available at Google Drive https://drive.google.com/drive/folders/1lgbNIrSSZ-ldLhkcL-ZetV7ymt-fmgGt.

### 2.6. Verification of Acr activity using resistance screening and the PICI system in *Escherichia coli* DH5α

We synthesized Acr candidates at Beijing Tsingke Biotech Co., Ltd. Each was cloned into a pBAD24 vector for arabinose-inducible expression under the araBAD promoter. For functional screening, we adopted a dual-reporter strategy combining a kanamycin-resistance assay (pRSFDuet-1) (Figure 2a, b) and a fluorescence-based PICI (plasmid interference with CRISPR interference) reporter system (pRSFDuet-eGFP) (Figure 2c, d). Spacers targeting kan and eGFP, together with their respective mismatch controls, were cloned into the gRNA expression cassettes of the pLaco-spCas9-kan and pLaco-spCas9-eGFP plasmids, respectively.

**Figure 2:**
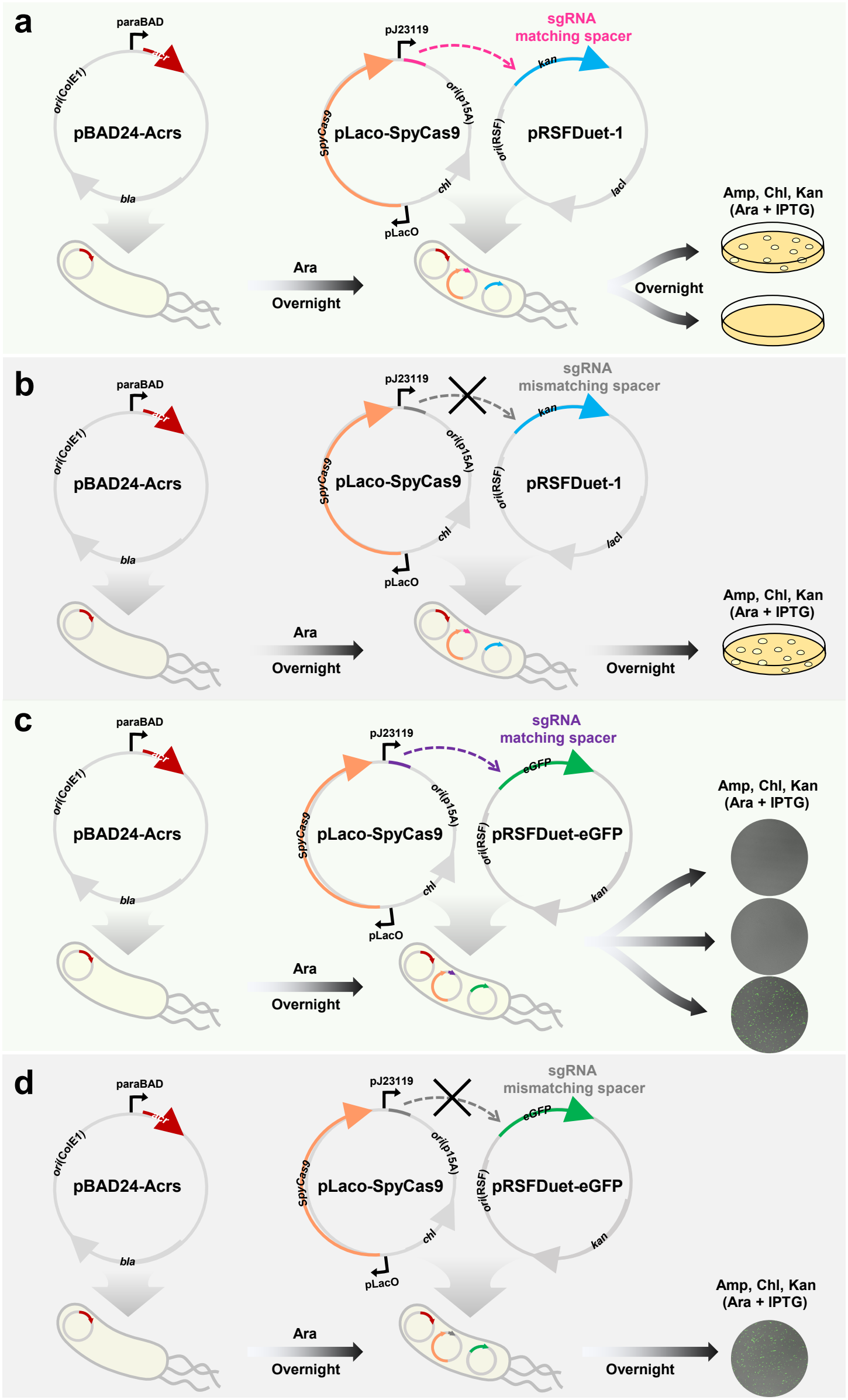
Experimental design for screening Acr candidates. (a) In the resistance screening experiment, the plasmid and experimental procedure for the experimental group in *E. coli*. (b) In the resistance screening experiment, the plasmid and experimental procedure for the positive control group in *E. coli*. (c) In the fluorescence validation experiment, the plasmid and experimental procedure for the experimental group in *E. coli*. (d) The plasmids and experimental procedure for the positive control group in *E. coli* during the fluorescence validation experiment. *bla*, ampicillin resistance gene; *kan*, kanamycin resistance gene; *chl*, chloramphenicol resistance gene; Ara, L-arabinose; Amp, ampicillin; Chl, chloramphenicol; Kan, kanamycin; IPTG, isopropyl-β-D-thiogalactopyranoside.

DH5α chemocompetent *E. coli* cells were prepared using the method proposed by Mandel et al. [42], and the candidate gene expression plasmids were sequentially transformed. Single colonies were grown overnight in LB medium with 0.2% arabinose and 50 µg/mL kanamycin to induce Acr expression, and these cultures were then used to prepare fresh competent cells. These cells were co-transformed with 50 ng each of the SpyCas9 plasmid (containing either matching or mismatching protospacer) and the relevant pRSFDuet-1 reporter plasmid. After 2 h recovery in LB with 0.2% arabinose, transformants were plated on LB agar supplemented with appropriate antibiotics (50 µg/mL ampicillin, 50 µg/mL kanamycin, 25 µg/mL chloramphenicol) and inducers (1 mM IPTG, 0.2% arabinose). Plates were incubated at 37°C for 24 h, and colony formation units (CFU) were imaged using a Cytiva Amersham ImageQuant 800 system. Acr inhibitory activity was quantified as the ratio of CFU between matching and mismatching protospacer conditions.

For fluorescence validation, the pRSFDuet-eGFP reporter was co-transformed with pLaco-spCas9 plasmids targeting eGFP (matching or mismatching) into DH5α strains. Cultures were transferred to LB liquid medium containing the same antibiotics and inducers. After 24 hours, the bacterial cells were collected and diluted to an OD_600_ = 1.0. Fluorescence images were acquired with a Nikon AX-SHR confocal microscope, and signal intensity was quantified using a multimode microplate reader (BioTek Synergy H1). All primers used in this study are available in Supplementary Table S1.

### 2.7. Statistical Analysis

The two-sided Wilcoxon signed-rank test and Mann–Whitney U test used in this study were performed using the SciPy package in Python. *P* < 0.05 was considered statistically significant.

## 3. RESULTS

### 3.1. A highly imbalanced benchmark for anti-CRISPR discovery

Bona fide Acrs are vastly outnumbered by non-Acr proteins in prokaryotes and viruses, so performance measured on balanced datasets can substantially underestimate the false discoveries encountered during genome mining. We therefore constructed a 1:37 positive-to-negative benchmark. The complete dataset was subsequently partitioned into training, validation, and test sets in an 8:1:1 ratio. To verify that focal loss balances recall and precision, we trained conservative and balanced versions of five models using soft-precision and focal losses, respectively. To reduce dependence on a single random partition, the splitting and evaluation procedure was repeated 10 times using independent random seeds, and performance was summarized across these repeated runs. We first evaluated the conservative versions (optimized via soft-precision) of the five models—SingleProtrans, SinglePST, SinglePST_SO, CMF and CMF_SO on the testing dataset. All models achieved high overall accuracy and AUC (**A**rea **U**nder the receiver operating characteristic **C**urve) (Figure 3a) together with uniformly high precision, indicating a low proportion of false discoveries among their positive predictions. However, the models differed substantially in recall, which ranged from ∼0.687 for SingleProtrans to 0.758 for CMF_SO, which indicates that their high precision was achieved at the expense of incomplete recovery of true positives.

**Figure 3:**
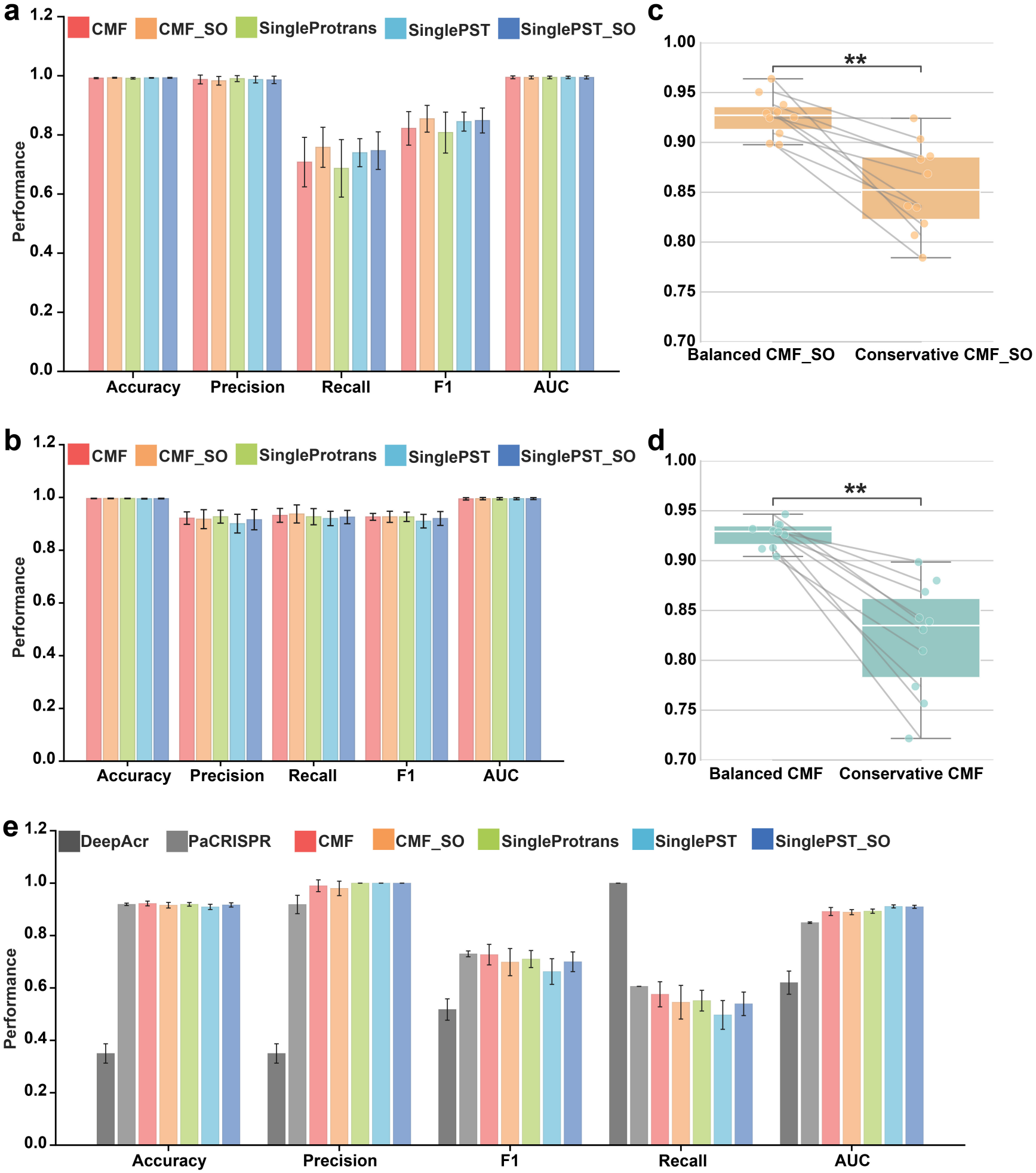
The comparison of different models. We developed five distinct model architectures including CMF, CMF_SO, SingleProtrans, SinglePST, and SinglePST_SO. Each architecture was trained using two loss functions soft precision and focal loss, respectively. Models optimized with soft precision are designated as conservative, whereas those trained with focal loss are referred to as the balanced version. (a) Comparison of models in the conservative version using different testing datasets. (b) Comparison of models in the balanced version. (c) F1-score comparison between the conservative CMF_SO and balanced CMF_SO. (d) F1-score comparison between the conservative CMF and balanced CMF. \*\**P* < 0.01. Error bars in panels (a)–(d) were calculated from multiple runs using 8:1:1 data splits under different random seeds. (e) Comparison of our method, DeepAcr, and PaCRISPR on the hold-out set comprising 33 Acrs and 150 negative proteins. In this comparison, the model was retrained from scratch after all hold-out sequences had been removed. Error bars in panel (e) were calculated from five independent hold-out tests.

We next assessed the balanced versions (optimized via focal loss) of the same five embeddings. The balanced models increased recall and F1-score relative to their conservative counterparts, with a moderate reduction in precision (Figure 3b). Multimodal models (CMF and CMF_SO) generally outperformed unimodal models in recall and F1. Introducing focal loss substantially improved the balance between precision and recall. In the balanced setting, the highest precision remained approximately 92% (Figure 3b), representing an acceptable decrease relative to the conservative setting (Figure 3a), while AUC consistently remained above 99%. More importantly, F1-score increased by approximately 8%**–**15%, reflecting a marked improvement in the overall trade-off between precision and recall. When comparing balanced and conservative variants of CMF and CMF_SO directly, the improvement in F1-score was statistically significant (Figure 3c, d, two-sided Wilcoxon signed-rank test, *P* < 0.01 for both comparisons). Additionally, across matched data splits, sequence–structure fusion improved recall and F1 relative to the corresponding unimodal representations.

Among the algorithms and tools developed for Acr identification, only a few, including AcRanker [16], the method by *Gussow et al*. [15], DeepAcr [19], and PaCRISPR [21], have received experimental validation. Among these, our previous work demonstrated that PaCRISPR exhibits superior predictive performance compared to the earlier tool AcRanker [16]. Additionally, PaCRISPR has also been used by Merchant et al. to prioritize de novo-designed Acr candidates for experimental validation [43]. Therefore, it is an excellent Acr prediction tool. Furthermore, among Acr predictors supported by experimental validation, DeepAcr and PaCRISPR have publicly accessible implementations. We therefore benchmarked our method against these two tools. Although the method reported by Gussow et al. [15] was also supported by experimental data, it was not included because no public implementation was available. We constructed a hold-out comparison set comprising 33 experimentally validated Acrs reported since the publication of Anti-CRISPRdb v2.2 and 150 negatives randomly sampled from the benchmark dataset. All 183 sequences were excluded before training, and the model was retrained from scratch using only the remaining data. The retrained model was then evaluated on the hold-out set. The process was repeated 5 times to reduce dependence on a single random selection of negative samples. The positive sequences retained for training showed no detectable or very low similarity to the 33 hold-out Acrs based on the default BLASTp parameters. Moreover, the benchmark negative dataset had already been deduplicated at 70% sequence identity during its construction, thereby limiting sequence redundancy between the remaining negatives and the 150 hold-out negatives. On this evaluation, DeepAcr achieved a recall of 1.00 but a precision of 0.35, corresponding to a false discovery rate of 0.65. PaCRISPR achieved a precision of 0.92 and a recall of 0.606, whereas balanced CMF achieved a precision of 0.99 ± 0.022 and a mean recall of 0.576. Thus, our method reduced the proportion of false discoveries while retaining recall comparable to PaCRISPR (Figure 3e).

### 3.2. Evaluation in non-Acr-rich genomic backgrounds

We assessed whether our method generalized to independent datasets and whether it could maintain performance in non-Acr-rich backgrounds. To further evaluate prediction performance, we first collected entries that shared neither sequence nor structural similarity with known Acrs (Construction of the putative hard-negative set, Supplementary materials). Bona fide Acrs are rare in genomic data, and the selected proteins showed no detectable sequence or structural similarity to known Acrs. We therefore expected most proteins in this dataset to be non-Acrs, although a few unrecognized Acrs may still be present. We designated Dataset S1 as a similarity-depleted, putative hard-negative set. These were then assessed using our three balanced versions (CMF, CMF_SO, SingleProtrans), alongside two published tools, PaCRISPR and DeepAcr. An effective prediction tool should assign low Acr confidence score to the vast majority of these entries in Dataset S1. Prediction scores from our models were concentrated near zero for most Dataset S1 entries (Figure 4a). By contrast, DeepAcr assigned relatively high prediction scores to most entries in Dataset S1, assigning higher Acr scores to a larger fraction of entries than our models and PaCRISPR (Figure 4a). PaCRISPR assigned relatively low prediction scores to most entries in Dataset S1, but the peaks of the fitted curves from our methods were shifted further toward lower scores. To examine model behavior on more Acr-like proteins, we collected a second set of entries from TypeDB that exhibited sequence and structural similarity to reference Acr queries (Construction of the Acr-like enrichment set, Supplementary materials). We designated Dataset S2 as an Acr-like enrichment set. Balanced SingleProtrans and balanced CMF_SO assigned predictions with probability larger than 0.5 to all eight entries for which results from every comparator were available (Figure 4b). Although DeepAcr also assigned probabilities above 0.5 to the eight entries in Dataset S2 with results from all comparators, it assigned high Acr-confidence scores to a large fraction of Dataset S1 entries (Figure 4a, b). Both PaCRISPR and balanced CMF assigned query entries probabilities greater than 0.5 to seven of the eight entries (Figure 4b), while balanced CMF markedly reduced the predicted score on Dataset S1 compared with PaCRISPR (Figure 4a). It is worth noting that all 927 proteins in Dataset S1 were derived from prophage regions, and prophages are also an important source of naturally occurring Acrs. Therefore, compared with the negative samples obtained through uniform sampling across entire genomes, the proteins in Dataset S1 share a more similar genomic background with some known Acrs. At the same time, none of these proteins exhibited sequence or structural similarity to known Acrs. Given the rarity of Acrs in natural genomes, we have reason to believe that the vast majority of proteins in this dataset are non-Acrs. Thus, Dataset S1 allowed us, to some extent, to evaluate the model using putative negative samples that were more biologically comparable to the positive samples, providing additional evidence of the model’s ability to distinguish Acrs from non-Acrs in similar genomic contexts.

**Figure 4:**
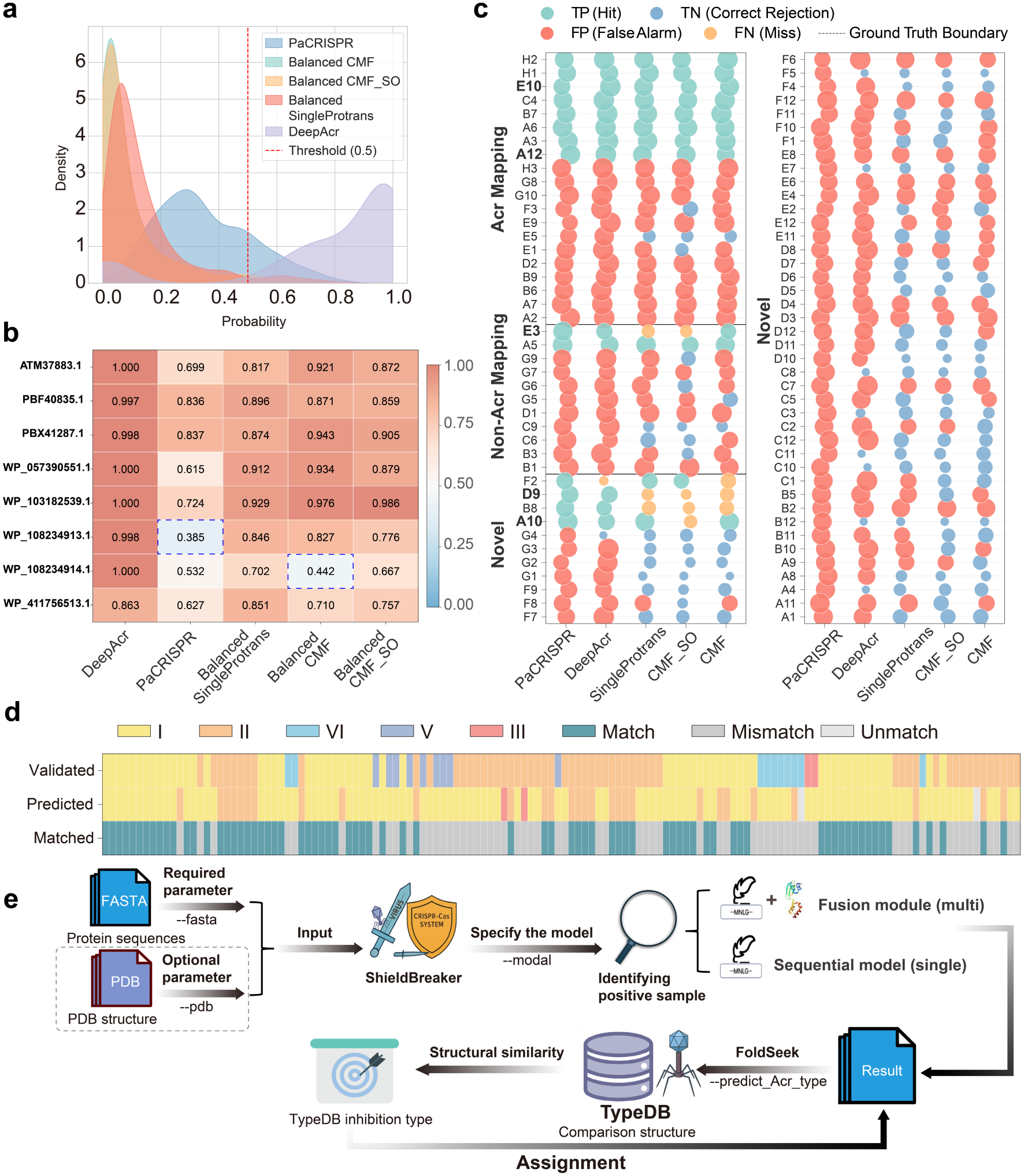
Exploratory score distributions on similarity-defined datasets, gold-standard benchmarking, and the ShieldBreaker workflow. (a) The confidence distribution based on Dataset S1, a dataset comprising sequences that share neither sequence nor structural similarity with known Acrs. Therefore, Dataset S1 is a similarity-depleted collection. Theoretically, prediction scores were concentrated near zero for most Dataset S1 entries. (b) Prediction score distributions for the eight entries in Dataset S2 (10 entries in total) with predictions available from all methods. (c) This panel illustrates the comparative performance of our method against other approaches on an independent dataset. The evaluation is based on data recently published by Merchant et al. The 84 proteins were generated independently and had experimentally determined activity labels. (d) Structure-based alignment for inferring inhibitory types of Acrs. The y-axis organizes the data into three tracks. The first row represents the known, experimentally validated inhibitory types; the second row labels the predicted types; and the third row depicts the consistency between the prediction and the validation Acrs. (e) The workflow of ShieldBreaker. We integrated the predictive model and the inhibition-type inference into the ShieldBreaker toolkit.

We next evaluated the models on a set of *de novo*-designed Acr candidates reported by *Merchant et al.* [43]. In their study, the generative model Evo (version 1.5) was used to design 84 candidates, of which 14 were experimentally validated as active and 70 were inactive. Because these 84 sequences were generated independently and have experimentally determined active/inactive labels, this dataset provides our test of generalization. On this benchmark, PaCRISPR classified all 84 proteins as Acrs, recovering all 14 active proteins. In contrast, the balanced SingleProtrans correctly excluded 32, while our balanced CMF_SO correctly excluded 43; correspondingly, in the analysis of the 14 proteins with inhibitory activity, the balanced CMF_SO correctly identified 10 bona fide Acrs. On this high-quality independent dataset, the fusion model (balanced CMF_SO) correctly rejected 11 more inactive proteins than the sequence-only model (balanced SingleProtrans), at the cost of identifying one fewer active protein (Figure 4c and Supplementary Table S2). Based on the above analysis, we conclude that, once the model has adequately learned the features of negative samples from a large, highly imbalanced dataset, incorporating structural information can further improve its ability to exclude non-Acr proteins while maintaining a recall rate comparable to that of PaCRISPR (a state-of-the-art Acr prediction tool). This is of particular practical importance when experimental resources are limited, as it allows researchers to retain as many candidates with genuine inhibitory activity as possible while minimizing unnecessary experimental validation.

### 3.3. Structure-guided inference supports prioritization of likely inhibitory types

Because candidate discovery alone provides limited functional annotations, we next asked whether structural similarity could support prioritization of likely inhibitory types for newly predicted Acrs. To this end, we constructed a structural reference database, named TypeDB (method section for more details), comprising 31,371 entries with three-dimensional conformations predicted by ESMFold. Each entry was annotated with a putative inhibitory type corresponding to the CRISPR-Cas system encoded in the host genome. This annotation was guided by the self-targeting hypothesis, which posits that Acrs encoded in self-targeting strains are likely to inhibit the host’s CRISPR–Cas system to prevent autoimmunity.

To test structure-based inhibitory type inference, we collected 136 entries from Anti-CRISPRdb (v2.2). After excluding the 136 entries from TypeDB, we aligned them structurally against TypeDB using Foldseek [44]. We used the experimentally validated inhibitory types from Anti-CRISPRdb as the ground truth, while those derived from alignment against TypeDB were treated as the inferred inhibition types. Based on the top structural matches, 74 of the 136 Acrs were assigned to the correct inhibitory type, corresponding to an accuracy of 54.4% (74/136) (Figure 4d). Although the accuracy dropped to 36% (49/136) when predicting specific Acr families (Supplementary Figure S1), this still exceeds the accuracy of random guessing (8.3%, 1/12). These analyses suggest that structural similarity retains useful signal for prioritizing likely inhibitory types. At the same time, this inference framework should be interpreted cautiously. Its performance depends on the completeness and annotation quality of TypeDB, and the current annotations are themselves partly based on the self-targeting hypothesis rather than direct functional characterization. For this reason, we view this method as a practical strategy for candidate prioritization rather than definitive classification of inhibitory type. Additionally, previous works have demonstrated that structure-guided methods can provide valuable insights into Acr discovery [45, 46], also demonstrating that structure-alignment can provide useful information.

We further incorporated both the Acr discovery method and the structure-guided inhibitory-type inference into the ShieldBreaker toolkit (Figure 4e). This implementation provides prediction for large-scale screening and experimental prioritization.

### 3.4. Genome-scale mining expands the catalog of putative Acr candidates

Having established the discovery framework, we next applied ShieldBreaker to large-scale Acr mining in prokaryotic and viral genomes. To enrich for plausible Acr candidates, we used a genomic neighborhood strategy based on known Acr and anti-CRISPR-associated (Aca) genes as anchors. The former was obtained from Anti-CRISPRdb v2.2 [47] and publicly available Acrs reported since the release of Anti-CRISPRdb v2.2, while the latter (Aca) were retrieved from the online Acr registry [48]. Specifically, the five (for Acr-centered) or three (for Aca-centered) flanking genes upstream and downstream of these anchors were incorporated into the Acr-centered and Aca-centered candidate datasets, respectively (Supplementary Figure S2). A similar guilt-by-association strategy is widely used in functional element mining [49, 50], and this strategy enabled us to focus the search on genomic contexts more likely to harbor Acr-related genes. In parallel, we applied a PSI-BLAST dual-threshold screening strategy to construct a remote-similarity dataset by extracting sequences with e-values ranging between 1 × 10^−5^ and 1 × 10^−2^. These procedures yielded three candidate datasets for large-scale screening, and they are an Acr-centered set, an Aca-centered set and a remote-similarity set, respectively (The construction of Anti-CRISPRdb v3.0, Supplementary materials). Given the size of these datasets and the computational cost of generating the required structural inputs, we used balanced SingleProtrans for exhaustive screening. This choice was made for computational efficiency rather than because the multimodal models were dispensable. Candidate sequences were then aligned against Anti-CRISPRdb (v2.2) using BLASTp with thresholds of e-value ≤ 1 × 10^−5^, sequence identity ≥ 50% and coverage > 40%. Entries lacking matches to previously catalogued records were retained as newly mined putative Acrs. To facilitate community access and downstream validation, all unmatched entries were incorporated into Anti-CRISPRdb v3, together with the records from version 2.2 (The construction of Anti-CRISPRdb v3.0, Supplementary materials). The updated database contains more than 27,760 entries, including both experimentally validated Acrs and computationally predicted candidates. In this way, the updated resource integrates experimentally supported Acrs with newly predicted candidates generated by ShieldBreaker (balanced SingleProtrans model). Additional functions of Anti-CRISPRdb 3.0, including literature organization and interactive access modules, were also implemented to improve usability. Overall, this large-scale mining effort expands the candidate anti-CRISPR landscape and provides a resource for future functional characterization. Furthermore, we should note that before wet-lab validation, candidates selected from the database need to undergo further screening using the ShieldBreaker-integrated fusion models.

Since Anti-CRISPRdb release [47, 51], it has played an important role in the discovery of novel anti-CRISPR (Acr) proteins, and numerous Acr mining studies have utilized the sequences included in this database to construct model training sets. It is worth pointing out that this study combines genomic neighborhood analysis, PSI-BLAST-based remote homology searching, and our independently developed ShieldBreaker to further expand the resources of candidate Acr sequences. For subsequent studies that intend to select candidate proteins from this database for experimental validation, we recommend employing the sequence–structure fusion model CMF_SO integrated in ShieldBreaker for secondary screening. As demonstrated by the independent evaluation results in Section 3.2, CMF_SO is able to maintain a relatively high recall of positive samples while effectively reducing false-positive predictions, thereby improving the reliability of candidate protein selection and the efficiency of subsequent experimental validation.

### 3.5. Experimental validation identifies two previously uncharacterized AcrIIA families

Based on decision scores, we selected 30 SpyCas9-inhibiting Acr candidates from Anti-CRISPRdb v3.0. Given the ability of sequence–structure fusion to reduce false-positive predictions, as demonstrated for CMF_SO in Section 3.2, we further evaluated these candidates using ShieldBreaker CMF_SO to increase confidence in Acr prediction. Twenty-nine candidates passed this additional screening step (Supplementary Table S3). However, we still performed experimental validation on the 30 candidates. This design was intended to examine whether CMF_SO correctly excluded the false-positive Acr among them. We then synthesized the candidates and assessed their ability to inhibit SpyCas9 in an exogenous CRISPR–Cas9 expression system (method section for more details). Briefly, the assay included a pRSFDuet-1 reporter plasmid carrying either a matching protospacer or a mismatching control. Acr activity was quantified by comparing the CFU (colony formation units) ratio between these two conditions. AcrIIA4, AcrIIA5, and AcrIIA34 served as positive controls, and the empty pBAD24 vector served as the negative control. The experimental results demonstrated that seven candidates produced reproducible SpyCas9-inhibition phenotypes (Acr-1, Acr-2, Acr-4, Acr-6, Acr-9, Acr-19, and Acr-22), whereas Acr-5 showed only a weak effect and was therefore not considered a validated Acr in subsequent functional analyses (Figure 5a and Supplementary Table S4). In addition, for the candidate protein WP_302147953.1, CMF_SO predicted it as a non-Acr, whereas balanced SingleProtrans predicted it as an Acr. Experimental results showed that this protein did not exhibit inhibitory activity against SpyCas9, consistent with the prediction of CMF_SO (Supplementary Table S3). The inhibitory strengths of the validated Acrs varied. In the bacterial resistance assay, Acr-1 produced a CFU-rescue effect comparable to those of AcrIIA4 and AcrIIA34, whereas Acr-2 exhibited the highest mean inhibitory activity among the tested candidates and showed a higher mean CFU-rescue effect than the positive controls AcrIIA4 and AcrIIA34 under the same bacterial assay conditions (Figure 5a). These results demonstrate that model-based prioritization can enrich functional Acrs from a substantially larger computational search space.

**Figure 5:**
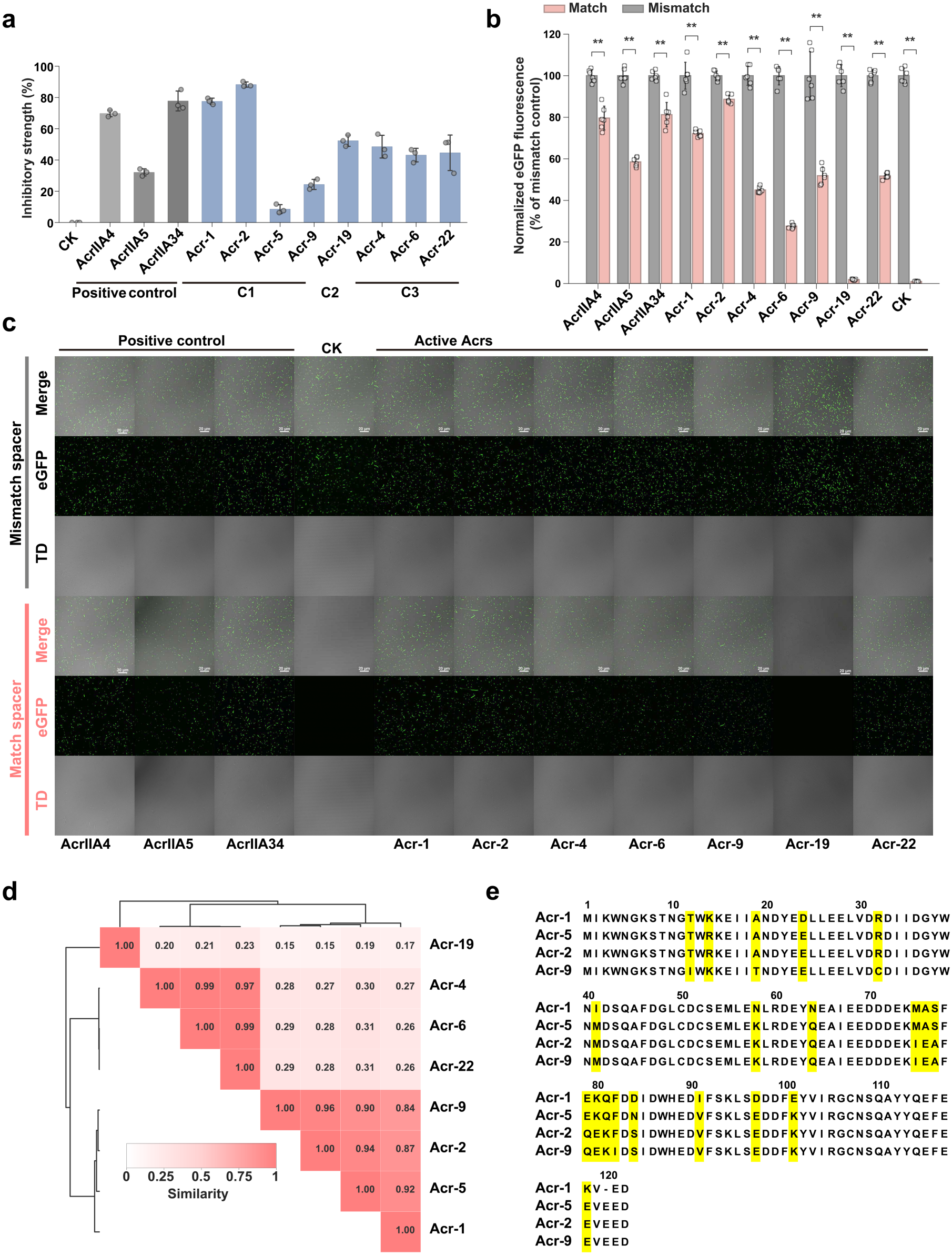
The experimental validation of Acrs. (a) CFU-rescue phenotypes of seven active candidates, one marginal candidate, and the indicated controls measured by *E. coli*-based screening system. Bar graph displaying the SpyCas9 inhibition activities of positive controls, negative controls, and Acr candidates screened in this work. Bars represent the mean ± SD of three biological replicates, and individual data points represent independent biological replicates. (b) eGFP fluorescence intensity of the Acr candidates. Bar graph shows the mean *eGFP* fluorescence intensity of positive controls, negative controls, and Acr candidates. Data were normalized to the mismatching spacer control for each group. Error bars represent the mean ± SD of six biological replicates. \*\**P* < 0.01 determined by Mann-Whitney U test. (c) Confocal images of *E. coli* for each control and Acr candidate tested against SpyCas9 using the PICI system. Bright-field and eGFP fluorescence channels are labeled on the left side of each row. (d) Pairwise similarity and UPGMA clustering of the analyzed protein sequences. Protein sequences were aligned using MUSCLE v5.3. Pairwise amino acid identity was calculated as the proportion of identical residues at alignment positions. Pairwise distances were defined as 1 minus amino acid identity and clustered using UPGMA (average linkage). The resulting identity matrix was visualized as an upper-triangular heat map using the clustermap function in the seaborn package. Cell values indicate pairwise amino acid identity, ranging from 0 to 1. (e) Conservation and variation site analysis. In this analysis, the MUSCLE (v5.3) program was used to perform the sequence alignment, and the colored amino acid residues were visualized using matplotlib. Variant sites are highlighted in yellow.

To gain preliminary mechanistic insight into these candidates, we employed the PICI (plasmid interference with CRISPR interference) reporter system proposed by Song *et al.* [52]. In this assay, higher fluorescence relative to the mismatching control suggests that an Acr blocks DNA binding or crRNA loading, whereas low fluorescence with high CFU survival implies inhibition of DNA cleavage (method section for more details). Because Acr-5 exhibited only negligible activity in the resistance assay, it was excluded from the PICI analysis. After normalizing cultures to equal OD_600_, we measured fluorescence for all seven active Acrs (Acr-1, Acr-2, Acr-4, Acr-6, Acr-9, Acr-19, and Acr-22) and controls (positive controls and CK). The positive controls AcrIIA4, AcrIIA5, and AcrIIA34 behaved as expected, and the negative control showed minimal and negligible signal, confirming assay reliability and validity (Figure 5b). Acr-1, Acr-2, Acr-4, Acr-6, Acr-9, and Acr-22 produced fluorescence responses consistent with their CFU-rescue phenotypes in the bacterial resistance assay, suggesting that they might exert inhibitory activity by blocking DNA binding or crRNA loading. By contrast, Acr-19 produced a weaker fluorescence response (Figure 5c) despite substantial CFU rescue (Figure 5a), a pattern consistent with inhibition at or downstream of target binding, potentially at the DNA-cleavage step. We then examined the sequence relationships among the seven validated Acrs and the Acr-5. Based on sequence features and sequence similarity–based clustering analysis, the eight entries could be grouped into three major groups (Figure 5d). Acr-1, Acr-2, Acr-5, and Acr-9 formed C1; Acr-19 formed C2; and Acr-4, Acr-6, and Acr-22 formed C3. Acrs within C1 and C3 showed high sequence identities (Figure 5d,e), yet their inhibitory activities differed substantially (Figure 5a,b). For example, Acr-5 clustered with highly active proteins in C1 but Acr-5 displayed much weaker activity (Figure 5a and Figure 5d), and the fluorescence within C3 also varied more than expected from sequence similarity alone. These observations indicate that overall sequence similarity is insufficient to explain inhibitory potency and suggest that local structural features or specific functional surfaces may play a more important role in determining activity. From a functional perspective, this finding provides support for the notion that sequence clustering does not necessarily correspond to functional clustering [53]. Anti-CRISPRs in C1 and C3 likely exert inhibitory activity by blocking DNA binding or crRNA loading. Furthermore, Acr-19, the sole member of C2, formed a separate branch, presenting an inhibitory strategy distinct from those of the other two clusters. This interpretation was further supported by its contrasting fluorescence and CFU-ratio in our above result (Figure 5a,b,c). We next examined how the three clusters identified in Figure 5d relate to known Acr families. We compared the seven experimentally validated Acrs with 128 nonredundant protein sequences from the Acr Registry [48]. Acr-5 was excluded because of its weak inhibitory activity. Among the 121 reference proteins reported in published journal articles, the highest global amino acid sequence identity to any of the seven Acrs was 24.24%. In a recent preprint study, Zheng et al. systematically screened hundreds of Acr homologs against SpyCas9 and SauCas9 in a eukaryotic system, providing valuable insights into the functional diversity and evolution of Acr families [54]. Notably, we found that Acr-4, Acr-6, and Acr-22 from C3 are closely related to AcrIIA39 reported by Zheng et al., sharing a sequence identity of 96.43%–97.86% in global. Based on the above, we identify two previously uncharacterized AcrIIA families. Following previously established nomenclature [48], we named the newly identified anti-CRISPRs as follows: AcrIIA39.2, AcrIIA39.3 and AcrIIA39.4 (Acr-4, Acr-6 and Acr-22) for C3, AcrIIA41.1, AcrIIA41.2, AcrIIA41.3 (Acr-1, Acr-2 and Acr-9) for C1; AcrIIA42 (Acr-19) for C2 (Supplementary Table S4). Together, these results expand the experimentally supported repertoire of SpyCas9-inhibiting anti-CRISPRs and identify two previously uncharacterized AcrIIA families as well as three recently reported AcrIIA39 members.

## 4. DISCUSSION

Anti-CRISPR discovery remains constrained by two features and they are evolutionary divergence in sequence [55] and rarity in real genomic backgrounds. The second of these has been underappreciated. In practical genome mining, the dominant challenge is not merely to recover known Acrs, but to accurately exclude true negatives from a vast and highly heterogeneous non-Acr background. This rarity of true Acrs in non-Acr genomic backgrounds helps explain why methods that perform well in balanced settings may still generate substantial false-positives. For example, DeepAcr exhibited a false-positive rate of 87.1% on the Merchant et al. dataset, misclassifying 61 of the 70 inactive proteins as positive. By explicitly modelling highly imbalanced genomic conditions using uniform sampling, we improve candidate prioritization in a setting that is more relevant to downstream experimental screening. Using a gold-standard set of 84 *de novo*-designed proteins recently published by Merchant et al. (14 active, 70 inactive) [43], balanced SingleProtrans and balanced CMF_SO successfully identified 11 and 10 active sequences among the 14 Acrs, respectively, meanwhile they also correctly rejected 32 and 43 of the 70 inactive proteins, respectively, corresponding to false-positive rates of 54.3% and 38.6%. This indicates that the introduction of structural information more effectively excluded false-positive samples. We argue that when wet-lab resources are limited, models should prioritize precision without significantly sacrificing recall. Additionally, determining the inhibitory type of a putative Acr is crucial for its experimental validation and downstream application. Conventional methods infer the inhibitory type based on genomic context [56–58]. Rather than treating Acr prediction as a binary task, our framework couples candidate identification with the inference of inhibitory types. Specifically, we introduced a workflow ShieldBreaker integrating Foldseek to align candidates against TypeDB, a structural reference database of proteins derived from self-targeting prophage regions. Our structure-guided inference of likely inhibitory type suggests that structural similarity can retain useful signal of inhibitory type. However, the inhibitory type from this inference should be interpreted cautiously. Its performance depends on the completeness and annotation quality of TypeDB, and the present implementation is better viewed as a prioritization strategy than as definitive inhibitory type classification. Nonetheless, it provides a practical way to narrow the search space for experimental follow-up. With the continuous accumulation of anti-CRISPRs, the high-quality TypeDB database will be gradually refined, which will further improve the accuracy of Acr inhibition type inference.

Experimental validation of model-prioritized candidates identified three AcrIIA families (two previously uncharacterized Acr families and the recently reported AcrIIA39 family) including seven active anti-CRISPRs. Members of family 1 (Acr-1, Acr-2, Acr-5, and Acr-9) share 84–96% sequence identity. Family 2 consists solely of Acr-19, and family 3 is composed of Acr-4, Acr-6, and Acr-22. Notably, AcrIIA41.2 (Acr-2) in family 1 exhibits strong inhibitory activity against SpyCas9, exceeding that of the widely used AcrIIA4 under the conditions of the bacterial resistance assay, and AcrIIA41.2 therefore warrants further evaluation as a regulator of SpyCas9 activity. Beyond that, our results also highlight a limitation of sequence-based functional inference. Although sequence clustering and similarity are commonly used as proxies for functional relatedness, our systematic analysis indicates that high sequence similarity did not always show comparable inhibitory activity, indicating that overall sequence relatedness is insufficient to predict inhibitory strength. For example, Acr-1, Acr-2, Acr-5, and Acr-9 form a highly similar sequence cluster (Figure 5d), presenting extensive sequence conservation with several localized variant sites (Figure 5e), yet display substantial variation in their inhibitory strength. Acr-5 and Acr-1 (AcrIIA41.1) share 92% amino-acid identity in the global alignment, but shows markedly reduced inhibitory activity compared with Acr-2 and Acr-1.

Within family 1, AcrIIA41.1 shows inhibitory potency comparable to AcrIIA4, and may interact with the HNH domain of SpyCas9 (Figure 6a). SpyCas9 has multi-functional domains [59], and we combined fluorescence experiments with AlphaFold structure predictions (Figure 6b), tentatively hypothesizing that Acr-2 (AcrIIA41.2) may interfere with SpyCas9-DNA binding by interacting with the active pockets formed by SpyCas9’s α-helical lobe (REC), HNH domain, and C-terminal domain (CTD). The current known type AcrIIAs employ diverse mechanisms to inhibit the activity of SpyCas9. For example, some prevent RNP-DNA binding (e.g., AcrIIA2, AcrIIA4) [60, 61], others interfere with transcription (AcrIIA1, AcrIIA15) [60, 62], inhibit the HNH nuclease domain (AcrIIA14) [63], or impair Cas9 activity through other mechanisms, including alterations in target DNA topology [4, 64, 65]. That is to say several structurally characterized Acrs interact predominantly with localized regions of Cas9, whereas Acr-2 is predicted to contact multiple domains of SpyCas9 (Figure 6b). Therefore, compared to previously reported Acr proteins with structural information, Acr-2 identified in this study exhibits a potentially distinct interaction mode in structural predictions. This difference might suggest that Acr-2 (AcrIIA41.2) may achieve efficient inhibition of SpyCas9 through a potentially distinct structural mode of inhibition. This prediction is consistent with our experimental results, which demonstrated that Acr-2 possesses potent inhibitory activity against SpyCas9 (Figure 5a-c). Elucidating the specific structural basis of this mechanism will be a key focus of our subsequent research. The other family of Acrs (Acr-4 (AcrIIA39.2), Acr-6 (AcrIIA39.3), Acr-22 (AcrIIA39.4)) exhibit weaker inhibitory activity than the first class (Figure 5a). AlphaFold predictions suggest they primarily contact the REC domain (Figure 6c-e), which plays a crucial role in maintaining protein conformation and sgRNA binding. This may explain the DNA binding interference observed in the fluorescence reporting system (Figure 5b,c). Compared to Acr-1 (AcrIIA41.1) and Acr-2 (AcrIIA41.2), these proteins occupy the Cas9 active pocket incompletely, which may constitute their lower inhibitory efficacy (Figure 5a). Furthermore, they may also exert inhibitory effects by interfering with RNP assembly. The above findings suggest mechanistic heterogeneity among the newly identified families.

**Figure 6:**
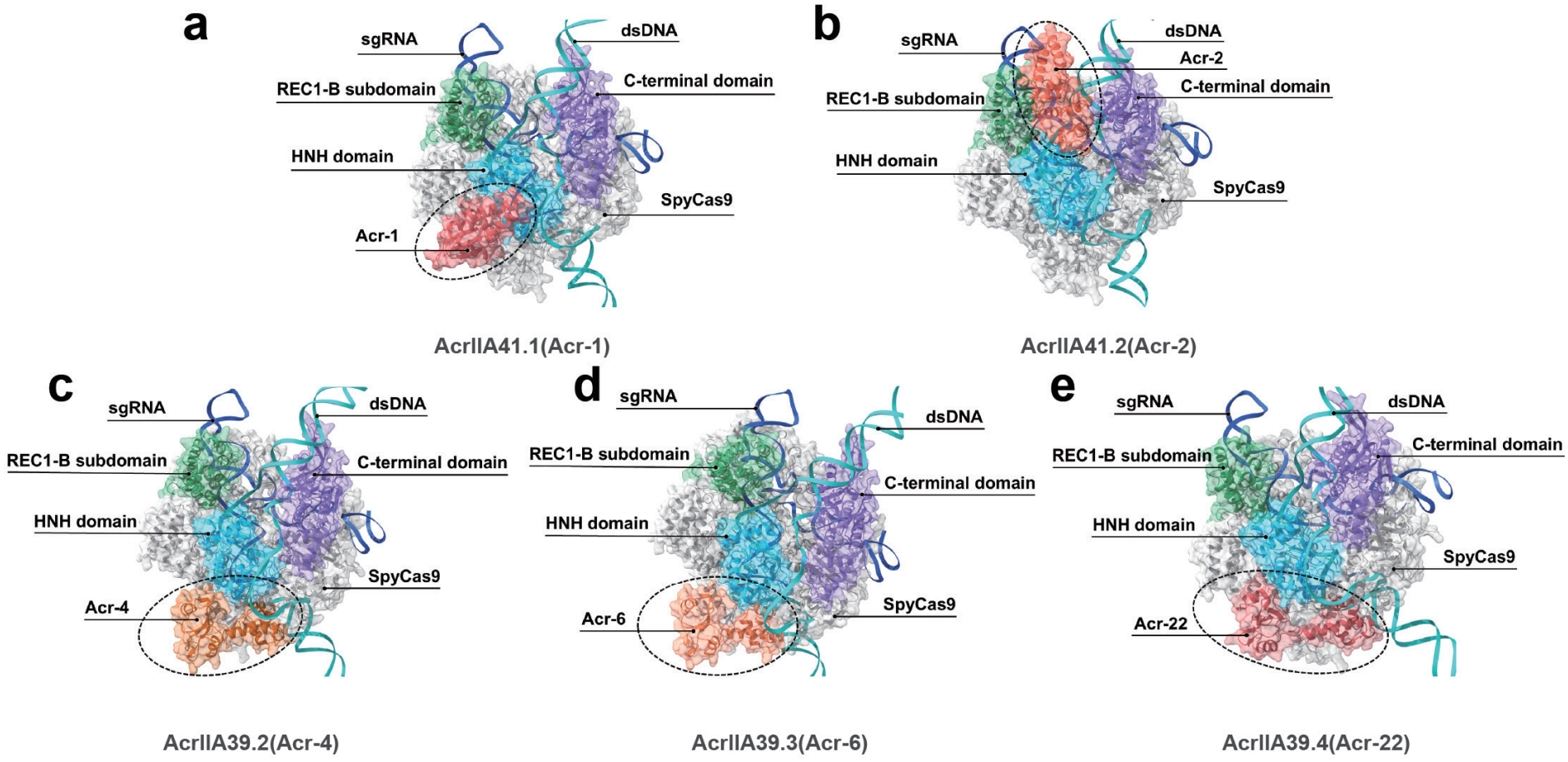
AlphaFold3-predicted structures of Acr-SpyCas9 complexes. (a) and (b) Tertiary structure of the Acr-1 (AcrIIA41.1)-SpyCas9-sgRNA-targeting DNA complex and tertiary structure of the Acr-2 (AcrIIA41.2)-SpyCas9-sgRNA-targeting DNA complex. (c-e) Tertiary structure of the Acr-SpyCas9-sgRNA-targeting DNA complex for the members of Acr-4 (AcrIIA39.2), Acr-6 (AcrIIA39.3) and Acr-22 (AcrIIA39.4). The dashed black circle highlights the key binding interface between Acr and the SpyCas9-sgRNA complex.

## 5. CONCLUSION

Anti-CRISPRs are rare, rapidly evolving, and poorly conserved at the sequence level. We therefore developed a framework that combines sequence and structure, with optimization for the severe class imbalance encountered in practical screening. Our method maintains high precision while reducing the number of inactive candidates taken forward for experimental testing, thereby improving the efficiency of large-scale genome screening. This strategy may also provide a useful framework for identifying other rapidly evolving and weakly conserved functional elements from genomic backgrounds. Based on our method, we further identified seven Acrs with inhibitory activity against SpyCas9, representing three AcrIIA families (two previously uncharacterized Acr families and the recently reported AcrIIA39 family). Among them, AcrIIA41.2 (Acr-2) showed strong inhibition of SpyCas9 under the same bacterial assay conditions. AlphaFold3 modeling suggested that AcrIIA41.2 may contact multiple regions of SpyCas9, providing a possible structural explanation for its strong activity. However, its precise mechanism will require further biochemical and structural validation. We further applied the framework to large-scale Acr mining across prokaryotic genomes and expanded Anti-CRISPRdb to integrate experimentally validated and computationally predicted Acrs.

## DATA AVAILABILITY

The ShieldBreaker source code is available at https://github.com/HangboZhu/Shield_Breaker.

The benchmark dataset comprising 1,421 positive Acrs and 52,824 negative sequences is available at https://huggingface.co/datasets/Jumbol/ShieldBreaker_Benchmark_Dataset.

Dataset S1 and Dataset S2 are available at https://huggingface.co/datasets/Jumbol/Acr_Prophage_External_Validation_Dataset.

TypeDB is available at https://drive.google.com/drive/folders/1lgbNIrSSZ-ldLhkcL-ZetV7ymt-fmgGt.

All mined and experimentally validated Acrs are accessible through Anti-CRISPRdb v3 at http://www.anti-crisprdb-v3.site/.

Intermediate data underlying Figure 4c is available at https://github.com/RiversDong/Anti-CRISPR.

AcrIIA39.2, AcrIIA39.3, and AcrIIA39.4 are available from NCBI under accession numbers WP_253544334.1, WP_016627647.1, and MCC4083888.1, respectively.

AcrIIA41.1, AcrIIA41.2, and AcrIIA41.3 are available from NCBI under accession numbers WP_252521109.1, WP_270336177.1, and WP_117567034.1, respectively.

AcrIIA42 is available from NCBI under accession number MBA8762907.1.

## SUPPLEMENTARY DATA

### Supplementary materials.docx

Supplementary Figure S1. The detection of Acr inhibitory sub-type based on structure alignment.

Supplementary Figure S2. Schematic overview of Anti-CRISPR mining strategies and data curation in Anti-CRISPRdb v3.0.

Construction of the putative hard-negative set (Dataset S1)

Construction of the Acr-like enrichment set (Dataset S2)

The construction of Anti-CRISPRdb v3.0

### Supplementary Tables.xlsx

Supplementary Table S1. Primers used for plasmid construction and experimental validation of anti-CRISPR activity in *Escherichia coli* DH5α.

Supplementary Table S2. Predicted results of testing Acr candidates generated by Merchant et al. [43]. They provided a total of 84 entries, of which 14 were experimentally confirmed as active and 70 as inactive. The label column denotes whether an entry is an Acr.

Supplementary Table S3. Thirty Acr candidates that were selected for experimental validation. Columns SingleProtrans, CMF, and CMF_SO represent distinct models implemented in our method. Further information is available in the main text; additional details can be found on our GitHub repository https://github.com/HangboZhu/Shield_Breaker.

Supplementary Table S4. Positive controls and seven Acrs experimentally validated in this study. To quantify the inhibitory activity of our candidate Acrs, we chose three previously validated Acrs as positive controls (AcrIIA4, AcrIIA5 and AcrIIA34). Acrs highlighted in yellow are the newly validated ones.

## ACKNOWLEDGEMENTS

We thank Dr. Zhen Liao, and Dr. Shijuan Wu for their insightful discussions. We are grateful to Prof. Zhang Zhang for his suggestions. We are grateful to Prof. Yong Tian for generously providing the pLaco-SpyCas9, pBAD24-AcrIIA23 and pRSFDuet-1 plasmids used in this study. We also appreciate Dr. Jiawei Wang and Prof. Trevor Lithgow for their assistance with PaCRISPR. During manuscript preparation, ChatGPT and Kimi3 were used for English-language editing and to improve readability. The graphical abstract was initially created using generative AI and subsequently refined by the authors.

## AUTHOR CONTRIBUTIONS

CZ, FG, YS and JW designed, supervised, and coordinated this work. CD and HZ conducted the computational analyses. HZ developed the ShieldBreaker code. JC performed the experimental validations. CD, HZ, and JC performed the AlphaFold3-based structural analyses. CD, HZ and JC wrote the manuscript, which was revised by CZ, FG, YS, CD, JW, HZ and JC. YY generated the figures. CJ performed structural alignments. LZ, CD and JZ built the database, and YZ contributed to the discussion. All authors edited the paper.

